# TRAF6-ubiquitinated STAT3 promotes mitochondrial bioenergetic function in brain endothelial cells

**DOI:** 10.64898/2026.12.21.775837

**Authors:** Matthew P Keasey, Chiharu Lovins, Theo Hagg

## Abstract

STAT3 promotes mitochondrial bioenergetic function upon activation of ser-727 (S727) and translocation to the mitochondria. We found a higher molecular weight (HMW) STAT3 band of ∼104 kDa in mitochondrial and cytoplasmic extracts which is highly phosphorylated on S727. Here, we show in well-characterized cultured mouse brain-derived immortalized microvascular bEnd5 endothelial cells (ECs) that the HMW is genuine STAT3 and the predominant newly expressed form. The majority of newly expressed STAT3 is ubiquitinated, most likely with two 8.8 kDa ubiquitins on one lysine through K63-linked and K48-linked poly-ubiquitination, which typically results in functional changes and proteosome degradation, respectively. The E3 ubiquitin ligase TRAF6 can ubiquitinate STAT3. Here, pharmacological TRAF6 inhibition reduced the amount of ubiquitinated 104 kDa HMW STAT3 within 4 h, but not the regular 86 kDa. Importantly, a 1 h TRAF6 inhibition reduced mitochondrial bioenergetic function in wild type but not STAT3 knockout ECs, as measured by oxygen consumption rate. This suggests that TRAF6 dynamically ubiquitinates STAT3, thereby, rapidly promoting mitochondrial function. Thus, bi-ubiquitinated pS727-STAT3 may be an important promoter of adaptive mitochondrial bioenergetic function in brain microvascular ECs.

## INTRODUCTION

Microvascular ECs depend on integrin receptor binding to extracellular matrix molecules and their detachment leads to apoptosis via reduced FAK signaling [1]. We discovered an integrin pathway involving FAK activation of S727-STAT3 [2] and which protects ECs against death [3, 4]. Microvascular ECs are among the most sensitive cells to central nervous system injury.

Their dysfunction leads to blood-brain-barrier breakdown [5] and tissue degeneration [6, 7]. This is in part due to the importance of mitochondrial function to ECs, which have a very high mitochondrial content in the brain [8, 9]. EC dysfunction and apoptosis occur in many diseases, including spinal cord injury [6], ischemic stroke [10], malaria [11], amyloid angiopathy [12] radiation injury [13] and HIV [14]. Intracellular signaling pathways that regulate mitochondrial bioenergetic function include JAK/STAT [15] and CaMKKβ [16].

S727-STAT3 activation and subsequent mitochondrial translocation plays a major, non-transcriptional, role in promoting mitochondrial bioenergetics, in part by interacting with ETC proteins [17, 18]. In the endoplasmic reticulum, STAT3 is anti-apoptotic by reducing Ca^++^ influx into mitochondria [19]. Mitochondrial STAT3 is predominantly activated on S727, not Y705 [4, 17]. We showed in mouse brain microvascular bEnd5 ECs that the integrin-FAK-STAT3 pathway rapidly and substantially promotes mitochondrial bioenergetics [4].

We found an ∼104 kDa HMW STAT3 in mitochondrial extracts [4], i.e., ∼18 kDa higher than the regular 86 kDa. Typically, only a very faint total STAT3 band appears but it is readily seen with pS727 antibodies [4], suggesting that most HMW STAT3 is activated but only some of the 86 kDa. Others also concluded that “*this form represents a low abundance modification of the STAT3 pool*” [20]. HMW STAT3 forms have been largely ignored in the literature or, more interesting, might be specific to some cells such as ECs. STAT3 has many different post-translational modifications and addition of 8.8 kDa ubiquitins would be expected to substantially increase its size. STAT3 can be mono-ubiquitinated on K97 [20] or poly-ubiquitinated on K180 [21], affecting its function rather than targeting STAT3 for proteosome degradation. Indeed, STAT3’s K63-linked poly-ubiquitination of K551 or K574 by the E3 ligase TRAF6 (TNF receptor associated factor 6) facilitates its membrane recruitment [22] and S727 phosphorylation by TBK1 [23]. Pellino1’s K63-linked ubiquitination of STAT3 increases the stability of its STAT3 phosphorylation [24].

Here, we determined in cultured mouse and human brain microvascular ECs whether HMW STAT3 is ubiquitinated by TRAF6 and its effect on mitochondrial bioenergetic function.

## RESULTS

### HMW STAT3 in ECs is genuine and can be activated

We used STAT3 overexpression to study HMW STAT3 because we [4] and others [20] found that the endogenous HMW form is only a minor pool, making its biochemical analyses very difficult. WT bEnd5 ECs transfected with GFP-tagged STAT3 48 h before showed two additional higher STAT3 bands in Western blots (Fig. 1A, upper panel). Increased pS727-STAT3 was detectable in both bands, but not after transfection with S727A functionally dead mutants (Fig. 1A, lower panel). Control GFP- and S727A-transfected ECs showed pS727 in both the endogenous 86 and 104 kDa positions, as before [4]. Moreover, HMW STAT3 disappeared after genomic STAT3 deletion (Fig. 1B). Next, we immunoprecipitated (IP’d) newly expressed GFP-STAT3 from transfected WT and STAT3 KO bEnd5 ECs. Upon transfection, a prominent additional STAT3 band appeared at 130 kDa and showed prominent pS727 staining (Fig. 1C). This suggests that the majority of newly expressed STAT3 is the 104 kDa HMW form (plus the 25 kDa GFP tag). Expressed S727A STAT3 mutants did not show pS727 (Fig. 1C).

**Figure 1.**
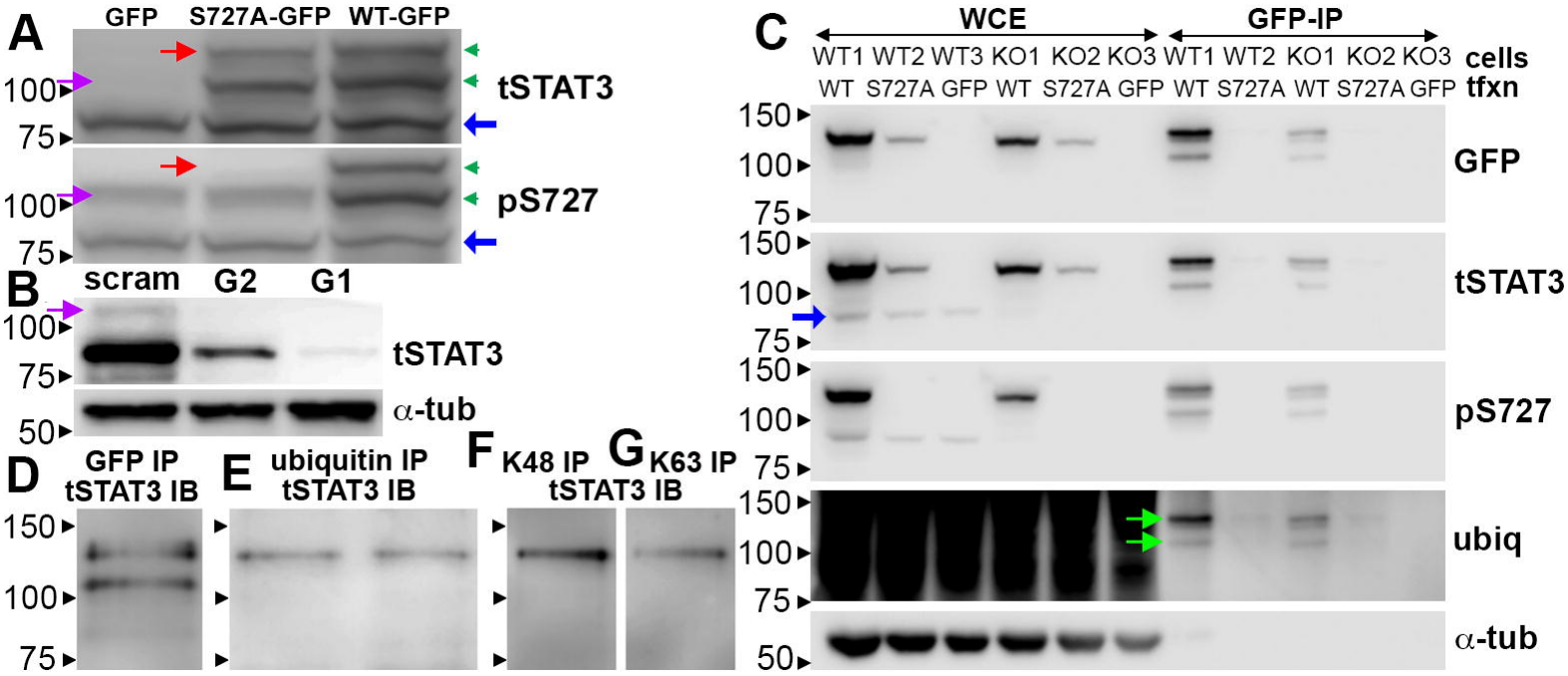
HMW STAT3 in ECs is ubiquitinated and its S727 can be activated. **A**) WT mouse brain-derived bEnd5 ECs were transfected (tfxn) with GFP, functionally dead S727A-STAT3 or WT-STAT3. Besides the native 86 kDa STAT3 (blue arrow), two bands (green arrowheads) appear in Western blots after STAT3-transfection (25 kDa higher due to GFP). A corresponding pS727 band is absent in the S727A mutant (red arrows). WT HMW p727 STAT3 can also be detected (purple arrow). **B**) STAT3 was deleted from bEnd5s by CRISPR-Cas9 using specific guide RNAs (G1,2, [4]), resulting in loss of 86 kDa and HMW STAT3 (purple arrow) compared to scrambled guide RNA. **C**) WT or STAT3 KO bEnd5s were transfected with WT or S727A STAT3-GFP, or GFP alone. Whole cell extracts (WCE) of individual wells show endogenous WT STAT3 (blue arrow) and expressed HMW STAT3 at ∼130 kDa (104 kDa STAT3 plus 25 kDa GFP) in Western blots. The S727A mutant seems to be expressed less efficiently. Expressed GFP only was seen at ∼30 kDa (lane 3 and 6, not shown). The newly expressed WT but not S727A STAT3 can be activated as shown by pS727 antibodies. Note that overexpressed WT STAT3 was much more abundant than endogenous STAT3. Upon IP with GFP antibody (GFP-IP), WT1 and KO1 show a prominent and two weaker ubiquitin bands in the same positions as GFP (green arrows). The α-tubulin loading control was not IP’d. **D**) GFP-IP’d EC extracts probed for STAT3 show both regular 86 kDa and 104 kDa STAT3. **E**) Extracts from two STAT3 KO bEnd5 lines transfected with STAT3-GFP were IP’d with pan-ubiquitin antibody and probed for STAT3, showing that HMW, but not 86 kDa, STAT3 is ubiquitinated. The same is seen after IP with **F**) K48- or **G**) K63-linked poly-ubiquitination antibodies. C-G = 2-4 experiments.

Together, these data confirm that HMW STAT3 is genuine and can be activated like the normally more abundant 86 kDa STAT3.

### HMW STAT3 in ECs is ubiquitinated

The same blots described above were probed with ubiquitin antibodies. This showed one prominent band in the same position as the GFP-IP’d STAT3 band (Fig. 1C), suggesting that the majority of STAT3 newly expressed during the 48 h transfection is immediately modified to HMW by ubiquitination. It and two weaker lower bands were also positive for pS727, indicating that they can be activated. Next, we IP’d bEnd5 extracts with antibodies against ubiquitin or K48- or K63-linked poly-ubiquitination, which are the main types of ubiquitination. Compared to the appearance of STAT3 bands in the regular 86 kDa and HMW positions (Fig. 1D), only one band appeared after IP with ubiquitin (Fig. 1E), K48 (Fig. 1F) or K63 (Fig. 1G) antibodies. Not seeing intermediate weights with the ubiquitin IP and seeing the same band with the poly-ubiquitination IP antibodies suggests that in ECs, regular 86 kDa STAT3 is poly-ubiquitinated by two 8.8 kDa ubiquitins attached to only one STAT3 lysine at a time to form the 104 kDa HMW STAT3. We previously also detected a minor band at ∼95 kDa ([4], Fig. 1C), probably representing the first ubiquitination during processing of endogenous STAT3.

### TRAF6 ubiquitinates STAT3

TRAF6 can ubiquitinate STAT3 in mouse embryonic fibroblasts upon Salmonella Typhimurium infection [22]. Here, WT bEnd5 ECs treated with a small molecule TRAF6 inhibitor showed a reduction of HMW STAT3 as early as 4 h, as shown by Western blotting for pS727-STAT3 (Fig. 2A), the most sensitive way to detect HMW STAT3. TRAF6 inhibition reduced HMW STAT3 by ∼50% (Fig. 2B), but not regular 86 kDa STAT3 (Fig. 2C). We used a longer 4 h time point to exclude general cytotoxicity as the cause for the 1 h drug effects on mitochondrial function (see below). The same was seen after 24 h of treatment and analyses of total STAT3 (Fig. 2D-F).

**Figure 2.**
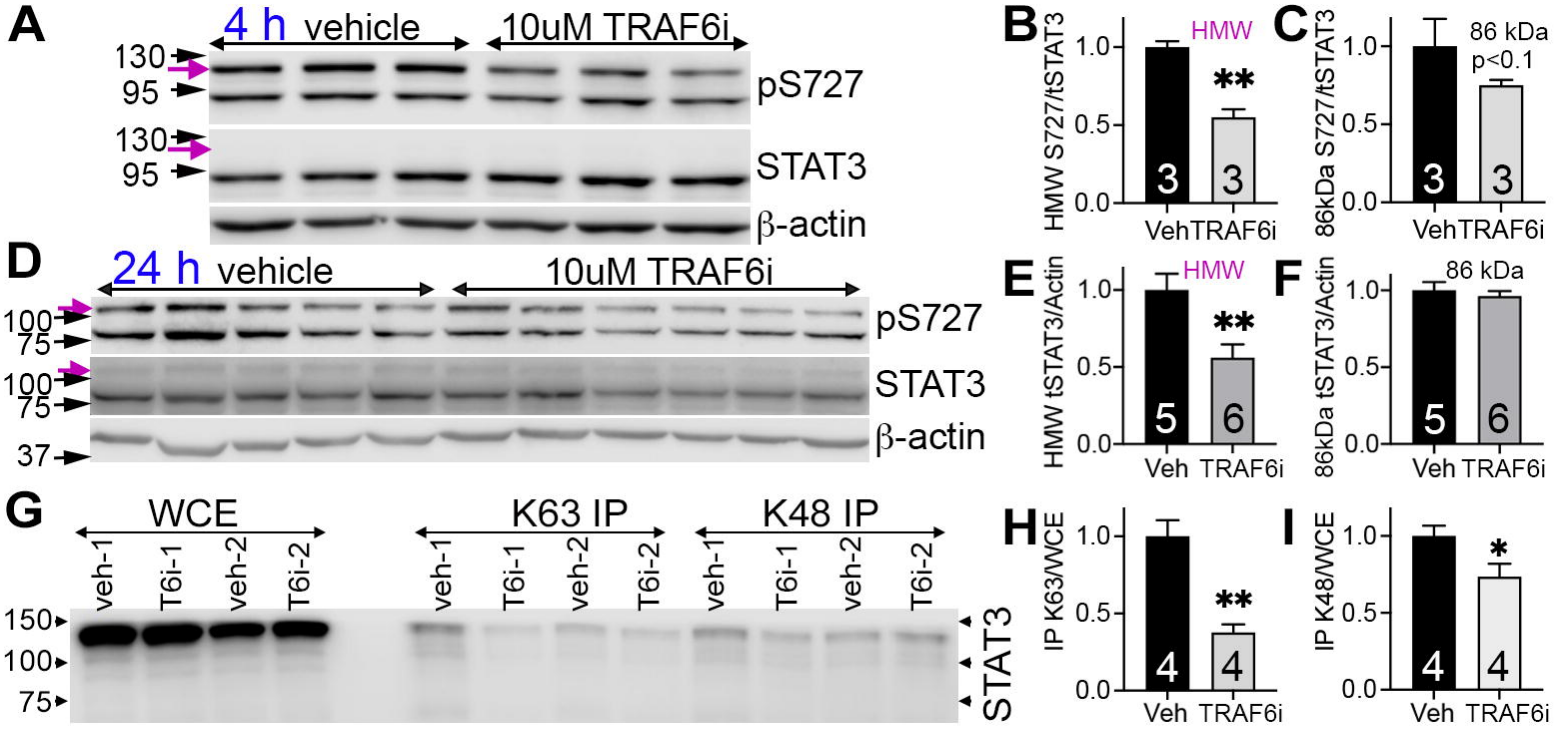
TRAF6 ubiquitinates STAT3. Treatment of WT bEnd5 ECs with 10 μM TRAF6 inhibitor 6877002 for 4 h (**A**) or 24 h (**D**) reduced HMW (purple arrows) but not 86 kDa STAT3, as shown in Western blots and confirmed by densitometry (HMW STAT3, **B,E**, 86 kDa STAT3, **C,F**). HMW STAT3 is a minor pool of total STAT3, as shown by the faint total STAT3 band, but is highly phosphorylated on S727 (purple arrows). Densitometry for (A) relied on pS727 staining because the STAT3 band was too weak. **G**) STAT3-GFP transfected STAT3 KO bEND5’s were treated with vehicle or TRAF6 inhibitor for 24 h. Whole cell extracts (WCE) IP’d with K63- or K48-linked poly-ubiquitination antibodies show a decrease of STAT3, as quantified by **H,I**) densitometry normalized to the WCE STAT3 input. Data are mean + SEM. Independent n’s are indicated in the graphs. *p<0.05, **p<0.01, ***p<0.01 by t-Test.

Next, WT bEnd5 ECs were treated for 24 h with TRAF6 inhibitor and extracts IP’d with K63- and K48-linked poly-ubiquitination antibodies. STAT3 staining of Western blots (Fig. 2G) and densitometry showed a reduction of ∼60% in K63- (Fig. 2H) and ∼25% in K48- (Fig. 2I) ubiquitination.

### TRAF6 rapidly promotes bioenergetic function through STAT3

Given the importance and rapidity of pS727-STAT3 in promoting mitochondrial bioenergetic function [4, 17, 18], we determined the involvement of TRAF6, which rapidly ubiquitinates STAT3 within the earliest measured 4 h treatment (Fig. 2A). We chose to use a pharmacological approach, rather than more lengthy genetic knockdown of TRAF6, to circumvent potential TRAF6-mediated transcriptional effects. A 1 h treatment with TRAF6 inhibitor reduced mitochondrial bioenergetics in WT (Fig. 3A,B), but, importantly, not in STAT3 KO bEnd5s (Fig. 3C,D). The 1 h time point allows maintenance of cells without CO2, which can interfere with the Seahorse assay. TRAF6 inhibition also decreased mitochondrial bioenergetic function in human cerebral microvascular ECs (Fig. 3E,F; which also have HMW STAT3 [30]), suggesting that this role is preserved among mammals.

**Figure 3.**
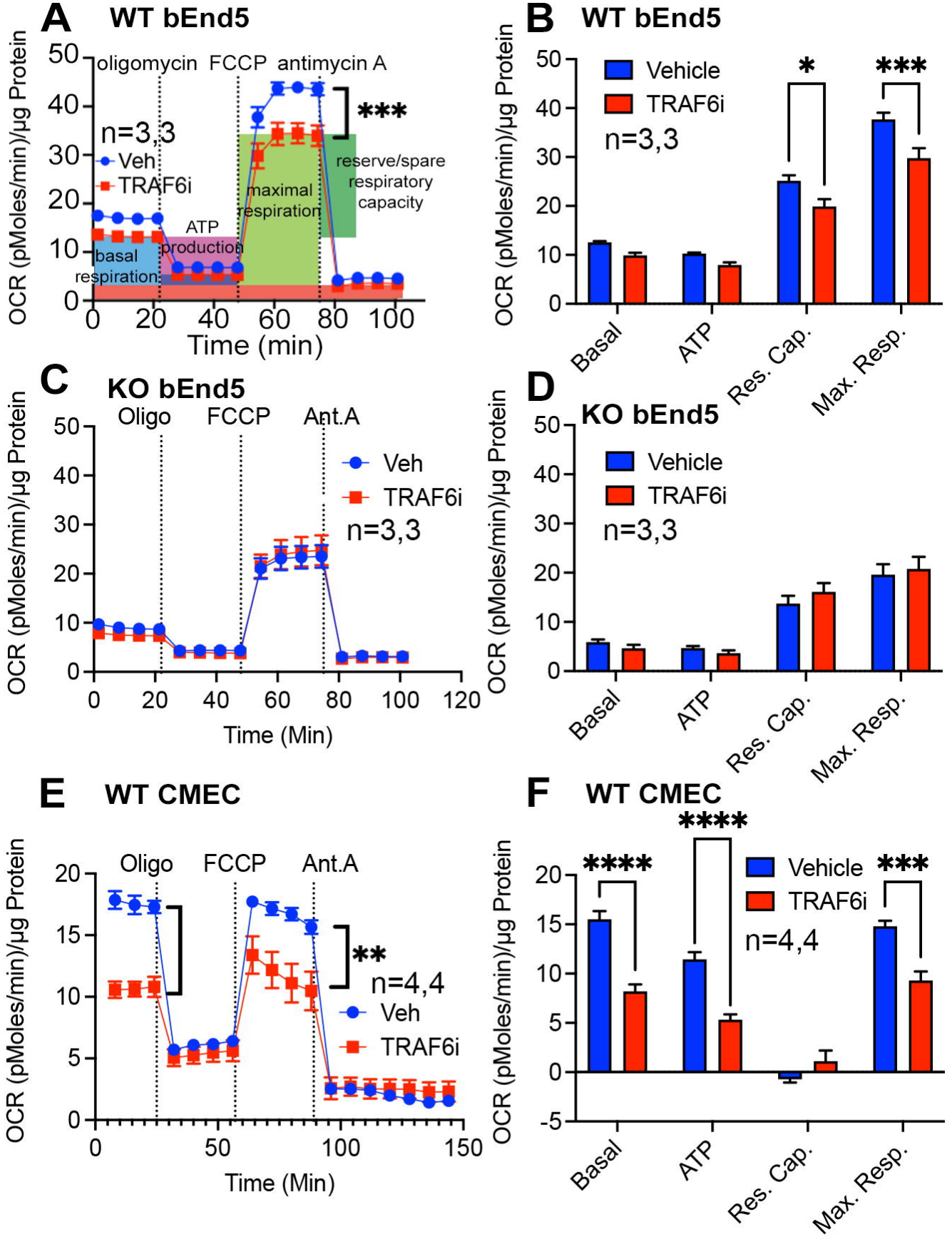
TRAF6 promotes mitochondrial function through STAT3. **A,B**) WT bEnd5 ECs were treated for 1 h with TRAF6 inhibitor (TRAF6i) before mitochondrial bioenergetics was measured by oxygen consumption rate (OCR). Calculations in (B,D,F) were made according to Agilent’s protocol, shown here for the red TRAF6i trace in (A). **C,D**) TRAF6 inhibition had no effect on STAT3 KO bEnd5s. **E,F**) TRAF6 inhibition also reduced mitochondrial bioenergetics in WT human cerebral microvascular ECs (CMECs). Data are mean + SEM. Independent n’s are indicated in the graphs. *p<0.05, **p <0.01, ***p<0.01 by two-way ANOVA with a Bonferroni post hoc test.

## DISCUSSION

Our STAT3 WT and mutant expression studies show that HMW STAT3 is genuine and is highly S727 phosphorylated, i.e., activated, compared to the normally more abundant 86 kDa STAT3. It is possible that this HMW form has been largely ignored because it is a very small pool of total STAT3 [4, 20] that does not show up well in Western blots probed for total STAT3. A more interesting possibility is that HMW STAT3 is specific to some cell types with high mitochondrial bioenergetic needs such as ECs, consistent with its absence in C6 astroglioma cells [2].

Our data suggest that STAT3 is poly-ubiquitinated by two 8.8 kDa ubiquitins attached to a single STAT3 lysine. Others have documented mono- [20] or poly-ubiquitination leading to even heavier STAT3 [21, 22], suggesting there are several ubiquitinated forms. Thus, STAT3 undergoes K63-linked poly-ubiquitination, which often improves function of proteins [31], in at least two cell types, ECs and HEK293 cells [22]. Our data also show K48-linked poly-ubiquitination, which typically leads to protein degradation [32]. It remains to be determined on which lysine(s) STAT3 is bi-ubiquitinated in ECs but could include K97 [20], K180 [21], K551 or K574 [22]. K180 is among four lysines most commonly listed in ubiquitin proteome databases (https://www.phosphosite.org/proteinAction.action?id=1050&showAllSites=true). and which are within the STAT3 coiled-coil domain, which binds other proteins [33, 34]. Another, K177, is involved in STAT3 SH2 domain binding to gp130 [35]. Thus, STAT3 ubiquitination might promote protein-protein binding, possibly for membrane recruitment [22] and phosphorylation [23].

TRAF6 may have a preference for K63-ubiquitination in some cells [22, 36], consistent with our finding of a higher reduction than that of K48-linked ubiquitination of STAT3 after TRAF6 inhibition. Inhibition of TRAF6 revealed a reduction of only ∼60% in K63 ubiquitination of STAT3, raising the possibility that other ubiquitin ligases are also involved. Besides TRAF6 [22, 23], Hectd3 can bind to STAT3 and ubiquitinate it on K180 for non-degradative poly-ubiquitination [21]. Pellino1 has also been identified to bind to and cause K63-linked ubiquitination of STAT3 [24]. COP1 can ubiquitinate STAT3 to target it for degradation [37].

Altogether, the current data suggests that TRAF6-ubiquitination of newly formed STAT3 results in increases in pS727-STAT3 and mitochondrial function, identifying a novel role for ubiquitinated STAT3. Thus, this small pool of STAT3 seems to be very important to cellular energy production. One mechanism might involve STAT3 recruitment upon ubiquitination and increased availability for its mitochondrial import to promote bioenergetics. TRAF6 mediates K63-linked poly-ubiquitination within the SH2 domain of STAT3, an essential step for STAT3 membrane recruitment and subsequent phosphorylation [22]. This is consistent with K63-ubiquitination promoting intracellular signaling [31, 32]. AKT is also recruited to cell membranes when ubiquitinated [36]. TRAF6’s mitochondrial localization (https://www.proteinatlas.org/ENSG00000175104-TRAF6/subcellular) suggests it could play that role at the mitochondrial surface.

Increased pS727 levels might be another mechanism by which STAT3 ubiquitination promotes mitochondrial function. The very small pool of HMW STAT3 has similarly thick pS727 bands as the much more abundant 86 kDa, indicating that it is highly S727 phosphorylated. TRAF6 ubiquitination facilitates S727 phosphorylation by TBK1 [23] and pellino1 increases the stability of STAT3 phosphorylation by K63-linked ubiquitination [24]. Moreover, S727 phosphorylation and dephosphorylation of HMW STAT3 in isolated mitochondria seems to change more rapidly compared to 86 kDa STAT3 [4], whose S727 activity is very stable [38]. Such rapidly increased pS727 can lead to nuclear to cytoplasm translocation and appearance of HMW bands [39], consistent with preferential pS727 activation of HMW STAT3. It remains to be determined whether pS727-HMW STAT3 preferentially associates with respiratory complex proteins relative to the 86 kDa pS727-STAT3.

TRAF6 ubiquitination of STAT3 is very rapid and dynamic, as we detected changes within 4 h of TRAF6 inhibitor treatment (Fig. 2A) and a reduction of mitochondrial function within 1 h. Thus, TRAF6-ubiquitination of HMW STAT3 may be part of a rapidly adaptive mechanism, possibly by mitochondrial recruitment or increased sensitivity of S727-STAT3 to phosphorylation. This would be important for brain ECs, where energy demands are highly variable over time and per region depending on local neuronal activity. Identifying mechanisms that regulate HMW STAT3 would add understanding how mitochondrial function in highly metabolically active organs can react quickly to changing energy needs and can be therapeutically modulated.

Mitochondrial bioenergetic activity is important for the function and survival of brain ECs, possibly because they have very high mitochondrial content [8, 9]. Prolonged mitochondrial dysfunction and failure plays a major role in apoptosis [40], e.g., by releasing cytochrome-c through the mitochondrial permeability transition pore, which STAT3 can reduce [18]. EC dysfunction, including blood-brain-barrier leakage [5], and apoptosis occur in many neural diseases including spinal cord injury [6] and stroke [10]. The TRAF6-STAT3 system in ECs may be a good target for developing treatments, as are ECs themselves [6]. It remains to be determined which signaling pathways upstream of TRAF6 are involved. Identifying those that promote mitochondrial function under normal and pathological conditions will help to develop treatments for various diseases, both neural and non-neural. Our results with ECs might also be relevant to angiogenesis and to other cell types, as they all contain mitochondria and utilize them to different extents for ATP production.

## CONCLUSIONS

Our data suggests that TRAF6 rapidly ubiquitinates newly expressed STAT3 to facilitate STAT3 activation to promote mitochondrial bioenergetic function. This small pool of bi-ubiquitinated and highly S727 phosphorylated STAT3 may promote adaptive mitochondrial function in brain microvascular ECs as an important mechanism supporting central nervous system function.

## METHODS

### Endothelial cell (EC) cultures

We used ECs because of the importance of mitochondrial bioenergetics for their function and survival in the nervous system. The cultures were performed as described [4]. We used murine ECs to facilitate translational work to mouse disease models and human ECs to increase the relevance of these studies. Immortalized mouse brain ECs named bEnd5 (# 96091930-1VL, Sigma, USA, [25, 26], were grown under standard conditions (37°C, 5% CO_2,_ 10% FBS instead of B27). Human cerebral microvascular ECs (CMECs, #CLU512, Cedarlane, Canada, [27]) were grown in EBM-2 medium plus 5% FBS, Pen-Strep, 1.4 μM hydrocortisone, 5 μg/ml ascorbic acid, 1/100 defined lipid concentrate, 10 mM HEPES, 1 ng/ml FGF2.

### Western blotting

To identify the various forms of STAT3 we used Western blotting. Cells were lysed using RIPA buffer as described [2]. Proteins were blotted onto PVDF membranes which were probed with primary antibodies (Table 1) and visualized with HRP-conjugated 2^nd^ antibodies and chemiluminescence.

**Table 1:** Primary antibodies.

| **Antibody** | **Dilution** | **Antibody Registry RRID** | **Cat#** | **Company** |
|---|---|---|---|---|
| α-tubulin | 1:5,000 | AB_2619646 | 2125 | Cell Signaling Technology |
| β-actin | 1:10,000 | AB_2223172 | 4970 | Cell Signaling Technology |
| K48-linked ubiquitination | 1:1,000 | AB_10859893 | 8081<br>(D9D5 clone) | Cell Signaling Technology |
| K63-linked ubiquitination | 1:1,000 | AB_10827985 | 5621<br>(D7A11 clone) | Cell Signaling Technology |
| pS727 STAT3 | 1:500 | AB_331589 | 9134 | Cell Signaling Technology |
| STAT3 | 1:1,000 | AB_2629499 | 12640 | Cell Signaling Technology |
| GFP | 1:1,000 | AB_627695 | 9996 | Santa Cruz Biotechnology |
| ubiquitin | 1:200 | AB_628423 | 8017 | Santa Cruz Biotechnology |

### GFP-STAT3

To facilitate the characterization of the small pool of HWM STAT3 we used an overexpression system. Green fluorescent protein (GFP)-STAT3 was produced by cloning mouse WT or S727A STAT3 into pcDNA 3.1 (+) plasmids as described [3]. In short, STAT3 was PCR amplified from mouse cDNA and ligated to GFP by fusion PCR. The resulting fragment was gel purified and directionally cloned into the pCDNA 3.1 expression cassette downstream of a CMV promoter. Plasmids were transfected into cells using Lipofectamine 3000 48 h before immunoprecipitation. CRISPR STAT3 KO was performed in bEnd5 cells as described [4].

### Immunoprecipitation

To characterize newly produced STAT3, we immunoprecipitated GFP-tagged STAT3 and STAT3 mutants. Immunoprecipitation was performed as described [2]. Whole cell extracts were prepared in ChIP dilution buffer (Cat#20-153, Millipore). IP antibodies (1:50 dilution, 10 ng antibody per ug protein) were incubated overnight at 4°C with 50 µg extract. Protein agarose A slurry (Millipore 16-157) was added (1/10 volume) and samples incubated at 4°C for 2-4 h, then centrifuged at 3,000g (4°C) for 30 min before 3x washes in Tris-Buffered Saline with Tween (TBST) and resuspension of protein in Laemmli sample buffer supplemented with BME.

### Mitochondrial bioenergetic function

To assess the effects of TRAF6 inhibition, we used the small molecule TRAF6 inhibitor 6877002 (Tocris 5602) which binds directly to a very specific docking site in the C-domain and was extensively characterized in silico, in vitro and in mice, including its functional specificity for CD40–TRAF6 and not CD40–TRAF 2, 3, and 5 [28, 29]. To assess the effects on mitochondrial bioenergetic function, we measured oxygen consumption as an indicator of oxidative phosphorylation by Agilent Seahorse as described [4], with bEnd5s at 4,716 cells/mm^2^ run on an XFp and CMECs at 1,887 cells/mm^2^ on an XF24 analyzer. OCR values were normalized against total protein/well established after the experiment by BCA assay according to manufacturer’s protocol (Cat#23225, Pierce). Basal respiration, ATP-linked respiration, reserve (spare) capacity, and maximal respiration were calculated according to the Agilent protocol (Fig. 3A).

## ACKNOWLEDGEMENTS

We have no competing interests. Funding was supported by NIH NS102745. MPK, CL, TH designed and performed experiments and analyzed data. TH, MPK wrote the paper. TH conceived the studies and produced the final figures. We appreciate DEL Lovins and the Molecular Biology Core for support, and Dr. Moorman for using his Seahorse.

## LIST OF ABBREVIATIONS

bEnd5: mouse brain endothelial cell line
CMEC: human cerebral microvascular endothelial cell line
EC: endothelial cell
GFP: green fluorescent protein
HMW: higher molecular weight
IP: immunoprecipitation
KO: knockout
pS727: phosphorylated S727 S727, serine-727
STAT3: signal transducer and activator of transcription 3
TRAF6: TNF receptor associated factor 6
TRAF6i: TRAF6 inhibition
WCE: Whole cell extracts
WT: wild type

## Notes

### Competing Interest Statement

The authors have declared no competing interest.

## BIBLIOGRAPHY

1. Ruoslahti E, Reed JC. Anchorage dependence, integrins, and apoptosis. Cell. 1994;77(4):477–8.

2. Keasey MP, Kang SS, Lovins C, Hagg T. Inhibition of a novel specific neuroglial integrin signaling pathway increases STAT3-mediated CNTF expression. Cell Commun Signal. 2013;11:35.

3. Banerjee K, Keasey MP, Razskazovskiy V, Visavadiya NP, Jia C, Hagg T. Reduced FAK-STAT3 signaling contributes to ER stress-induced mitochondrial dysfunction and death in endothelial cells. Cell Signal. 2017;36:154–62.

4. Visavadiya NP, Keasey MP, Razskazovskiy V, Banerjee K, Jia C, Lovins C, et al. Integrin-FAK signaling rapidly and potently promotes mitochondrial function through STAT3. Cell Commun Signal. 2016;14(1):32.

5. Prakash R, Carmichael ST. Blood-brain barrier breakdown and neovascularization processes after stroke and traumatic brain injury. Curr Opin Neurol. 2015;28(6):556–64.

6. Han S, Arnold SA, Sithu SD, Mahoney ET, Geralds JT, Tran P, et al. Rescuing vasculature with intravenous angiopoietin-1 and alpha v beta 3 integrin peptide is protective after spinal cord injury. Brain. 2010;133(Pt 4):1026–42.

7. Muradov JM, Ewan EE, Hagg T. Dorsal column sensory axons degenerate due to impaired microvascular perfusion after spinal cord injury in rats. Exp Neurol. 2013;249:59–73.

8. Oldendorf WH, Cornford ME, Brown WJ. The large apparent work capability of the blood-brain barrier: a study of the mitochondrial content of capillary endothelial cells in brain and other tissues of the rat. Ann Neurol. 1977;1(5):409–17.

9. Doll DN, Hu H, Sun J, Lewis SE, Simpkins JW, Ren X. Mitochondrial crisis in cerebrovascular endothelial cells opens the blood-brain barrier. Stroke. 2015;46(6):1681–9.

10. Zille M, Ikhsan M, Jiang Y, Lampe J, Wenzel J, Schwaninger M. The impact of endothelial cell death in the brain and its role after stroke: A systematic review. Cell Stress. 2019;3(11):330–47.

11. N’Dilimabaka N, Taoufiq Z, Zougbede S, Bonnefoy S, Lorthiois A, Couraud PO, et al. P. falciparum isolate-specific distinct patterns of induced apoptosis in pulmonary and brain endothelial cells. PLoS One. 2014;9(3):e90692.

12. Schultheiss C, Blechert B, Gaertner FC, Drecoll E, Mueller J, Weber GF, et al. In vivo characterization of endothelial cell activation in a transgenic mouse model of Alzheimer’s disease. Angiogenesis. 2006;9(2):59–65.

13. Li YQ, Chen P, Haimovitz-Friedman A, Reilly RM, Wong CS. Endothelial apoptosis initiates acute blood-brain barrier disruption after ionizing radiation. Cancer Res. 2003;63(18):5950–6.

14. Shi B, De Girolami U, He J, Wang S, Lorenzo A, Busciglio J, et al. Apoptosis induced by HIV-1 infection of the central nervous system. J Clin Invest. 1996;98(9):1979–90.

15. Chowdhury SR, Saleh A, Akude E, Smith DR, Morrow D, Tessler L, et al. Ciliary neurotrophic factor reverses aberrant mitochondrial bioenergetics through the JAK/STAT pathway in cultured sensory neurons derived from streptozotocin-induced diabetic rodents. Cell Mol Neurobiol. 2014;34(5):643–9.

16. Saleh A, Sabbir MG, Aghanoori MR, Smith DR, Roy Chowdhury SK, Tessler L, et al. Muscarinic Toxin 7 Signals Via Ca(2+)/Calmodulin-Dependent Protein Kinase Kinase beta to Augment Mitochondrial Function and Prevent Neurodegeneration. Mol Neurobiol. 2020;57(6):2521–38.

17. Wegrzyn J, Potla R, Chwae YJ, Sepuri NB, Zhang Q, Koeck T, et al. Function of mitochondrial Stat3 in cellular respiration. Science. 2009;323(5915):793–7.

18. Szczepanek K, Chen Q, Derecka M, Salloum FN, Zhang Q, Szelag M, et al. Mitochondrial-targeted Signal transducer and activator of transcription 3 (STAT3) protects against ischemia-induced changes in the electron transport chain and the generation of reactive oxygen species. J Biol Chem. 2011;286(34):29610–20.

19. Avalle L, Camporeale A, Morciano G, Caroccia N, Ghetti E, Orecchia V, et al. STAT3 localizes to the ER, acting as a gatekeeper for ER-mitochondrion Ca(2+) fluxes and apoptotic responses. Cell Death Differ. 2019;26(5):932–42.

20. Ray S, Zhao Y, Jamaluddin M, Edeh CB, Lee C, Brasier AR. Inducible STAT3 NH2 terminal mono-ubiquitination promotes BRD4 complex formation to regulate apoptosis. Cell Signal. 2014;26(7):1445–55.

21. Cho JJ, Xu Z, Parthasarathy U, Drashansky TT, Helm EY, Zuniga AN, et al. Hectd3 promotes pathogenic Th17 lineage through Stat3 activation and Malt1 signaling in neuroinflammation. Nat Commun. 2019;10(1):701.

22. Ruan HH, Zhang Z, Wang SY, Nickels LM, Tian L, Qiao JJ, et al. Tumor Necrosis Factor Receptor-Associated Factor 6 (TRAF6) Mediates Ubiquitination-Dependent STAT3 Activation upon Salmonella enterica Serovar Typhimurium Infection. Infect Immun. 2017;85(8).

23. Balic JJ, Albargy H, Luu K, Kirby FJ, Jayasekara WSN, Mansell F, et al. STAT3 serine phosphorylation is required for TLR4 metabolic reprogramming and IL-1beta expression. Nat Commun. 2020;11(1):3816.

24. Hwang S, Park J, Koo SY, Lee SY, Jo Y, Ryu D, et al. The ubiquitin ligase Pellino1 targets STAT3 to regulate macrophage-mediated inflammation and tumor development. Nat Commun. 2025;16(1):1256.

25. Reiss Y, Hoch G, Deutsch U, Engelhardt B. T cell interaction with ICAM-1-deficient endothelium in vitro: essential role for ICAM-1 and ICAM-2 in transendothelial migration of T cells. Eur J Immunol. 1998;28(10):3086–99.

26. Steiner O, Coisne C, Engelhardt B, Lyck R. Comparison of immortalized bEnd5 and primary mouse brain microvascular endothelial cells as in vitro blood-brain barrier models for the study of T cell extravasation. J Cereb Blood Flow Metab. 2011;31(1):315–27.

27. Weksler BB, Subileau EA, Perriere N, Charneau P, Holloway K, Leveque M, et al. Blood-brain barrier-specific properties of a human adult brain endothelial cell line. FASEB J. 2005;19(13):1872–4.

28. Chatzigeorgiou A, Seijkens T, Zarzycka B, Engel D, Poggi M, van den Berg S, et al. Blocking CD40-TRAF6 signaling is a therapeutic target in obesity-associated insulin resistance. Proc Natl Acad Sci U S A. 2014;111(7):2686–91.

29. Zarzycka B, Seijkens T, Nabuurs SB, Ritschel T, Grommes J, Soehnlein O, et al. Discovery of small molecule CD40-TRAF6 inhibitors. J Chem Inf Model. 2015;55(2):294–307.

30. Keasey MP, Razskazovskiy V, Jia C, Peterknecht ED, Bradshaw PC, Hagg T. PDIA3 inhibits mitochondrial respiratory function in brain endothelial cells and C. elegans through STAT3 signaling and decreases survival during oxygen-glucose deprivation. Cell Commun Signal. 2021;accepted.

31. Erpapazoglou Z, Walker O, Haguenauer-Tsapis R. Versatile roles of k63-linked ubiquitin chains in trafficking. Cells. 2014;3(4):1027–88.

32. Kwon YT, Ciechanover A. The Ubiquitin Code in the Ubiquitin-Proteasome System and Autophagy. Trends Biochem Sci. 2017;42(11):873–86.

33. Zhang X, Wrzeszczynska MH, Horvath CM, Darnell JE, Jr. Interacting regions in Stat3 and c-Jun that participate in cooperative transcriptional activation. Mol Cell Biol. 1999;19(10):7138–46.

34. Mattagajasingh SN, Yang XP, Irani K, Mattagajasingh I, Becker LC. Activation of Stat3 in endothelial cells following hypoxia-reoxygenation is mediated by Rac1 and protein Kinase C. Biochim Biophys Acta. 2012;1823(5):997–1006.

35. Zhang T, Kee WH, Seow KT, Fung W, Cao X. The coiled-coil domain of Stat3 is essential for its SH2 domain-mediated receptor binding and subsequent activation induced by epidermal growth factor and interleukin-6. Mol Cell Biol. 2000;20(19):7132–9.

36. Yang WL, Wang J, Chan CH, Lee SW, Campos AD, Lamothe B, et al. The E3 ligase TRAF6 regulates Akt ubiquitination and activation. Science. 2009;325(5944):1134–8.

37. Dallavalle C, Albino D, Civenni G, Merulla J, Ostano P, Mello-Grand M, et al. MicroRNA-424 impairs ubiquitination to activate STAT3 and promote prostate tumor progression. J Clin Invest. 2016;126(12):4585–602.

38. Sakaguchi M, Oka M, Iwasaki T, Fukami Y, Nishigori C. Role and regulation of STAT3 phosphorylation at Ser727 in melanocytes and melanoma cells. J Invest Dermatol. 2012;132(7):1877–85.

39. Woetmann A, Nielsen M, Christensen ST, Brockdorff J, Kaltoft K, Engel AM, et al. Inhibition of protein phosphatase 2A induces serine/threonine phosphorylation, subcellular redistribution, and functional inhibition of STAT3. Proc Natl Acad Sci U S A. 1999;96(19):10620–5.

40. Mattson MP, Kroemer G. Mitochondria in cell death: novel targets for neuroprotection and cardioprotection. Trends Mol Med. 2003;9(5):196–205.

